# Generalizable biosensor design using multidrug regulators as versatile scaffolds

**DOI:** 10.64898/2026.11.30.770293

**Authors:** Nicole Zhao, Jonathan Funk, Artem Gazizov, Pamela A. Silver, Simon d’Oelsnitz

## Abstract

Genetically encoded small-molecule biosensors underpin a wide range of synthetic biology applications. Their applications are limited by the time required for typical evolution campaigns and the lack of generalizability to other chemical targets. Here we characterize two bacterial multidrug regulators, RamR and MtrR, as broadly binding and evolvable biosensor scaffolds. We profiled their response to over 3,000 diverse pharmaceuticals, defining the chemical landscape accessible to each protein. Using this dataset, we benchmarked four classes of computational approaches for predicting compound response from chemical structure: structure-based co-folding, similarity in fingerprint and learned-embedding space, classical supervised learning, and a deep learning model. To map the mutational space available for engineering, we assessed over 10⁶ binding-pocket variants for each regulator and identified the substitutions that disrupt DNA binding. A single round of evolution identified biosensors that improved in sensitivity and/or selectivity for 13 chiral drug targets from RamR, and 8 steroid targets and 1 chiral drug target from MtrR. From RamR, we identified enantioselective biosensors for both enantiomers of praziquantel, bupivacaine, ketamine, and vesamicol and enantioselective sensors for only one enantiomer of citalopram, omeprazole, and tomoxetine. From MtrR, improvements were concentrated in sensitivity towards steroids, with improved variants for formestane, androstenedione, exemestane, boldione, ethinyl estradiol, 16-epiestriol, estradiol, estriol, and an enantioselective biosensor for R-Bay-K-8644. Our methods present RamR and MtrR as two complementary scaffolds for biosensor engineering and establish a route towards a broader panel of promiscuous, highly evolvable scaffolds for chemical-agnostic biosensor design.

## Introduction

Genetically encoded biosensors have enabled many modern applications in synthetic biology. Engineered bacteria carrying biosensor circuits have been implanted as living devices that release therapeutics^1^ on demand, imaged noninvasively in the gut by ultrasound^2^, used to evolve enzymes for asymmetrical^3^ biocatalysis, and read at a distance from drones and satellites through hyperspectral^4^ reporters. These circuits also function outside the cell and have been successfully incorporated into wearable textiles^5^ for biomolecule detection and to detect lead^6^ in drinking water.

Despite their versatility, their applications are limited by the compounds they can bind. In contrast to inducible expression systems based on LacI or TetR^7^, which rely on a cognate inducer, practical applications present a variety of target ligands – pharmaceuticals, metabolites, pollutants – for which pre-existing binders do not exist. Protein engineering techniques such as directed evolution are promising strategies to generate binders to novel compounds but can take months per target. These campaigns are also typically limited to searches centered around a known ligand, making targets outside familiar chemical neighborhoods difficult to reach. To enable the full range of applications biosensors could support, a rapid and systematic approach to chemical-agnostic biosensor design is needed.

We envision a biosensor engineering workflow that can take any chemical and return a sensor. Such a workflow relies on robust scaffolds bearing a few important traits. First, the scaffold should couple ligand binding to gene expression, so that any output – fluorescence, growth, payload delivery – can be modularly attached. Second, the scaffold should be broadly responsive and evolvable. Previous work on protein evolvability^8^ suggests that these are two connected rather than independent traits, where the promiscuous functions of the protein are also more adaptable. Third, the scaffold should function across host organisms and contexts. Ideally, a panel of such scaffolds can be established, each enabling access to a different region of chemical space.

While several promising biosensor scaffolds exist, few have all three traits. Computational design can now produce *de novo* scaffolds that bind a chosen molecule^9^, including scaffolds split into domains^10^ that reassemble upon ligand binding, which allows ligand detection to be coupled to a variety of readouts. These approaches design the binding site to fit a specific ligand, but the demonstrated scope has only been for a handful of compounds, so each new ligand is still its own design campaign. Recent work that developed the plant hormone receptor PYR1^11^ as a reprogrammable, broadly sensing scaffold is very promising, but the approach has not been generalized to other scaffolds and is thus limited to chemistry reachable by PYR1.

Prokaryotic multidrug efflux regulators offer a promising starting point for generalizing biosensor design. These transcription factors have evolved to detect chemically diverse toxins in the bacteria’s environment and are naturally promiscuous binders. Many of them have large binding pockets that can accommodate a variety of small molecules with different size, shape, and charge, making them ideal starting scaffolds for chemical-agnostic biosensor design. Successful binding activates or represses downstream gene expression, which allows target sensing to be paired to a variety of functional readouts. Prior work highlights their broad ligand range and evolvability: TetR family regulators RamR^12^ and TtgR^13^ have both been evolved into biosensors for diverse chemical ligands. However, data on their chemical responsiveness and evolvability remain sparse, limiting a systematic approach to biosensor design. Machine learning could in principle nominate novel targets. Trained on enough protein-chemical pairs, models can rank candidate ligands for a given protein sequence and direct experimental efforts towards compounds that stepwise evolution campaigns would not typically reach, as has been shown for enzyme-substrate^14^ pairs. However, large-scale, systematically characterized datasets mostly exist for variants of a single regulator^3^ against a small subset of ligands^13^. The chemical space accessible to a given transcription factor remains unmeasured.

Here we combine large-scale data generation with computation to establish a systematic approach towards biosensors for any small molecule. We identified two highly promiscuous multidrug regulators, RamR and MtrR, and then characterized their binding responses against 3,476 pharmaceutically relevant compounds. Collectively they responded to 25% of the screened library, each covering distinct and partially overlapping chemical spaces. Using this dataset, we benchmarked four classes of computational approaches for predicting compound response from chemical structure: structure-based co-folding, similarity in fingerprint and learned-embedding space, classical supervised learning, and a deep learning model. The performance of each was evaluated not only on prediction accuracy but also on the quantity of experimental data required. We observed that for RamR, supervised models significantly exceeded the performance of co-folding from roughly 160 experimentally labelled compounds, whereas for MtrR no such improvement appeared until 1,280 experimentally labelled compounds, suggesting that the value of experimental data is not generalizable between scaffolds. We evaluated 39,656 variants for RamR and 36,999 variants for MtrR for binding pocket mutations that preserve binding to the cognate operator sequence, identifying residues which can be mutated towards new ligand specificity without compromising repressor function. To demonstrate the speed and generalizability of the approach, we evolved biosensors for eight chiral drug targets with RamR and eight steroid targets and one chiral drug target with MtrR in a single round of evolution.

## Results

### Identifying broadly responsive multidrug regulators

We set out to identify promiscuous “generalist” multidrug regulators that could serve as reusable starting scaffolds for biosensor evolution. We were motivated by RamR, a TetR-family repressor of the ramA efflux activator in *Salmonella enterica*, which responds to multiple chemical ligands and tolerates binding pocket mutations that narrow its specificity while preserving allostery. We exploited these properties in our previous work evolving RamR into orthogonal biosensors for alkaloids and synthetic drugs. We reasoned that there exist other similarly promiscuous and evolvable multidrug regulators. In addition to RamR, we selected eight more multidrug regulators as putative generalists: TtgV, and TtgR, environmental efflux regulators; SCO4008, RamR, MtrR, MfsR, and CmeR, multidrug regulators with reported ligand promiscuity; Bm3R1, a known binder of several fatty acids; and MXV, identified through genome mining using Snowprint^15^. All are members of the TetR family of transcription factors, except TtgV, which is from the IclR family.

To measure multidrug regulator response to ligands, we constitutively expressed each multidrug regulator in a genetic circuit carrying its cognate promoter upstream of a fluorescence reporter gene, such that ligand binding releases the multidrug regulator from DNA and leads to reporter transcription (**Figure 1A)**. To characterize their binding response across a broad chemical space, we screened the nine biosensors against a panel of thirty-eight chemicals selected for their structural diversity and commercial relevance. This included seven phenolics and aromatics, six terpenoids, four alkaloids, fourteen synthetic drugs, and seven steroids and lipids (**Figure 1B**).

**Figure 1.**
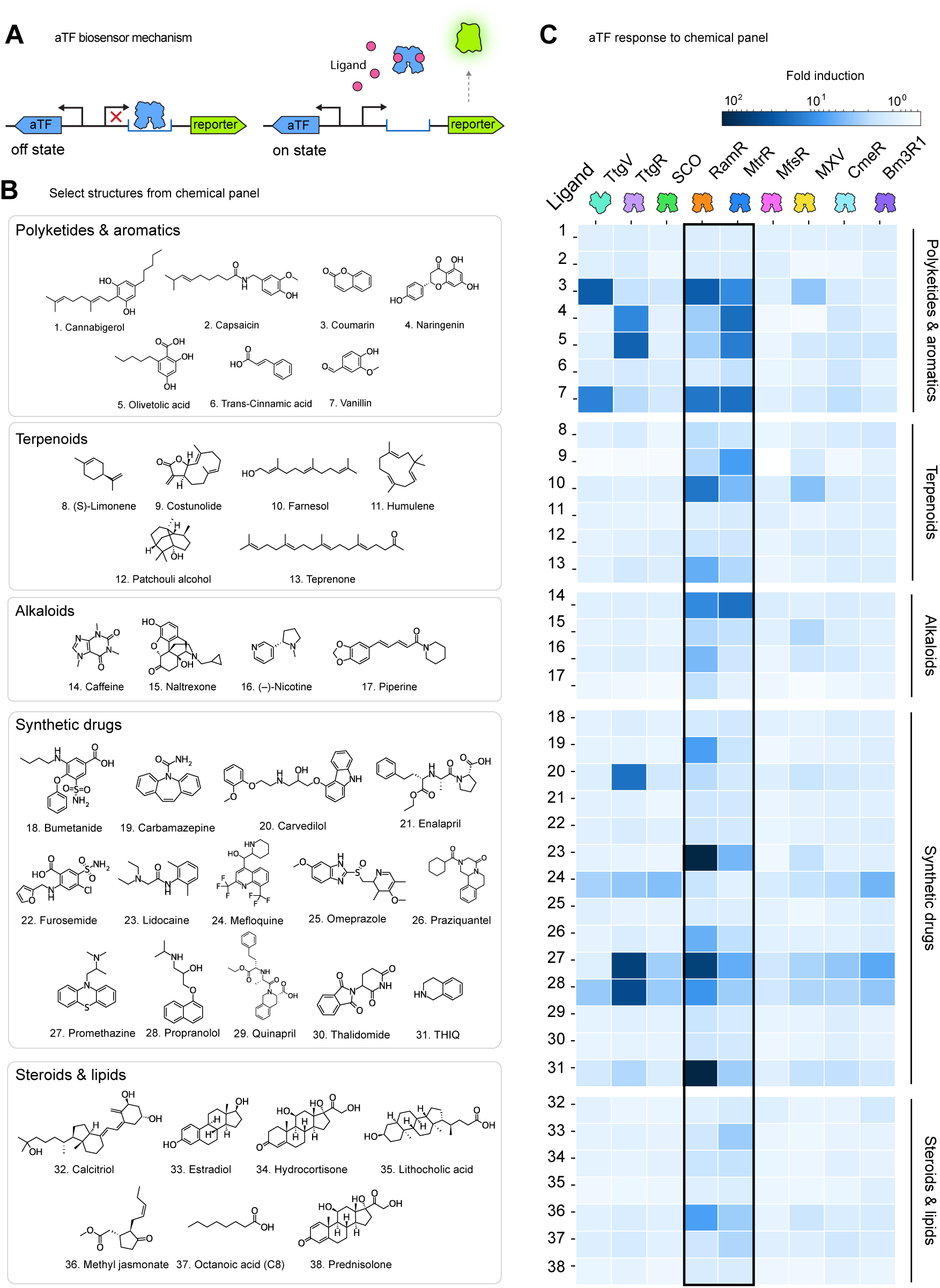
Discovery of generalist biosensors. (a) Genetic circuit links multidrug regulator-ligand binding to fluorescence expression. (b) Diverse chemicals spanning five distinct chemical classes formed a panel to assess multidrug regulator promiscuity. (c) A fluorescence-based screen assayed nine candidate promiscuous multidrug regulators against a panel of thirty-eight structurally diverse compounds. RamR and MtrR were identified as the most broadly responsive multidrug regulators across all five chemical classes.

We prioritized compounds that have current relevant bioproduction interest, such as two cannabinoid pathway intermediates (cannabigerol, olivetolic acid), four terpenoid fragrance and biofuel precursors (limonene, farnesol, patchoulol, humulene), and flavor compounds (vanillin). Since microbial production exists for many of these compounds, biosensors would enable high-throughput strain and enzyme screening^16^.

The compounds share little structure with one another: across all 703 pairwise comparisons the median ECFP4 Tanimoto coefficient is 0.09, where 1.0 would indicate identical fingerprints, and only three pairs exceed 0.5. Thirty-one distinct Murcko scaffolds are represented among the thirty-eight compounds. They span molecular weight 133 to 439 Da, cLogP −1.0 to 7.5 and topological polar surface area 0 to 123 Å².. A single dose fluorescence screen against the chemical panel (200 µM, biological duplicates) identified RamR and MtrR as the two most broadly responsive multidrug regulators, responding to 34% and 24% of the panel at 3x above baseline, respectively (**Figure 1C**).

### Profiling regulator specificity with large chemical libraries

To resolve a much higher solution of chemical specificity, we set out to characterize the chemical binding landscape of RamR and MtrR by screening the two multidrug regulators against 3,476 pharmaceutically relevant compounds at 200 μM in biological duplicates. The assay was performed in 384-well plates with 32 no-substrate negative control and 32 known-substrate positive control wells on each plate, giving a mean Z’ of 0.87 for RamR and 0.74 for MtrR and mean signal windows of 115-fold and 52-fold. After filtering for toxicity and autofluorescence, 3,297 compounds returned a usable measurement for both sensors. (Figure 2A). A 3-fold response was chosen as the activity threshold because it sits well above the noise floor on all plates and low responses in the wild-type protein can lead to strong sensors over iterative rounds of evolution.

**Figure 2.**
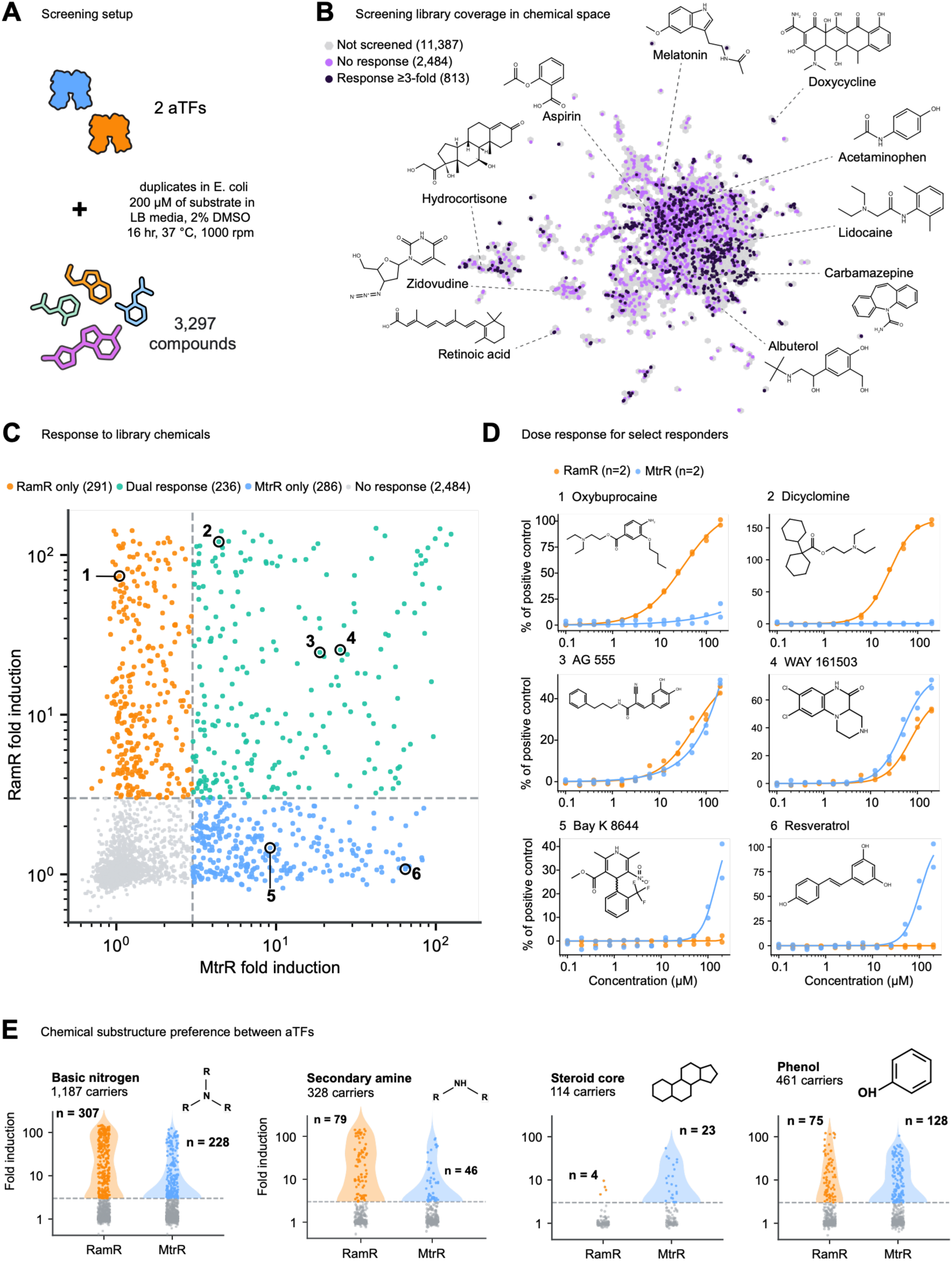
Large-scale characterization of protein-chemical landscapes of generalists. **(a)** RamR and MtrR were assayed against 3,297 library compounds in whole cell assays in 384-well plates, in which library compounds in 100% DMSO were added to 30 uL of cell culture in LB media, resulting in a final substrate concentration of 200 µM and final DMSO concentration of 2%. Assay plates were incubated for 16 hours at 37 ℃ in an incubator shaking at 1000 rpm. **(b)** All library compounds mapped in chemical space. Compounds with observed activity above 3-fold from either biosensor (n=813, dark purple) and compounds without any observed activity in either biosensor (n=2,484, light purple) were mapped to 11,387 compounds from the chEMBL drug library. Well-known compounds from the library are shown with respect to their position in chemical space. **(c)** Response to library compounds plotted by RamR and MtrR response with activity threshold at 3-fold above baseline of no compound. Both biosensors show overlapping and distinct preferences in chemical space. **(d)** Select dose responses from the dose-response validation are shown, with compounds that showed RamR-specific, MtrR-specific, and dual-response categories. **(e)** Select plots from the chemotype analysis show RamR and MtrR chemical preferences across the screening library.

The screening library was made up of mostly pharmaceutically relevant compounds based on biomanufacturing applications and the two biosensors’ previously observed binding preference for drug-like compounds. The screening library is composed of the Selleck FDA-approved 2023 library, the Tocriscreen Mini Library 3, and the eMolecules known bioactives library. The library sampled a substantial portion of the drug chemical space. Each chEMBL drug compound was matched to its nearest screening library analogue by ECFP4 Tanimoto similarity, and 5,251 of 11,387 ChEMBL compounds (46.1%) had a library analogue at a Tanimoto coefficient of 0.50 or above. The library is structurally diverse and 28.9% of compounds had no library neighbor above a Tanimoto coefficient of 0.40.

813 out of 3,297 compounds (24.7%) induced response above 3-fold from at least one sensor. Responders were distributed throughout the whole mapped chemical space rather than confined to one region, but many responders formed strong local clusters: 54% of responders also had a nearest neighbor responder, against 16.5% of non-responders. (**Figure 2B**). Several neighborhoods have response rates higher than the 24.7% baseline library response, including phenothiazines (22 of 25 screened compounds), quinolones (15 of 26), and flavones (10 of 25).

Despite RamR and MtrR both responding above 3-fold to around 16% of the total library compounds, their preferred chemistry only partially overlap: 291 compounds (8.8%) were RamR-selective, 286 compounds (8.7%) were MtrR-selective, and 236 (7.2%) compounds activated both sensors. (**Figure 2C**). To validate the single-dose screening results, 53 compounds (26 dual, 12 RamR-only, 15 MtrR-only) were measured across 12 concentrations from 0.1 to 200 μM in biological duplicates. **(Figure 2D).** 46 out of 53 (87%) responded above 3-fold to at least one biosensor, and 32 of 53 (60%) retained the original preference as observed from the primary screen. All 12 RamR selective compounds and 25 of 26 dual-activating compounds responded at least 3x above baseline according to the preference assigned from the primary screen against only 9 of 15 MtrR-selective compounds. Single-dose MtrR-selective compounds are therefore the least reliable category from the primary screen.

To identify the two biosensor’s unique chemical preferences, we grouped the library compounds into sixteen substructure classes and compared the fraction of compounds that reached 3-fold response from each biosensor. For each class, the fraction of compounds carrying the substructure reaching 3-fold was compared to the fraction among compounds lacking it, separately for each biosensor, so that each class is judged against the rest of the library rather than against an overall hit rate that already includes it. Despite both biosensors having a similar baseline response rate of 16%, each had substructures that it responded to far above or below the baseline. As expected for a library with predominately pharmaceutical compounds, basic nitrogen is the largest class examined (1,187 compounds). Both biosensors show above baseline response to basic nitrogen, but stronger preference is observed in RamR, with 25.9% of basic-nitrogen carrying compounds reaching 3-fold against 19.2% in MtrR (**Figure 2E**). Increased response towards the 328 compounds carrying secondary amine is only observed in RamR, with 24.1% of carrier compounds reaching 3-fold while only 14% in MtrR. Conversely, of the 461 compounds carrying phenol, only 16.3% induced response in RamR while 27.8% did in MtrR. RamR disprefers steroids - of the 114 steroid carrying compounds, only 3.5% induced RamR compared to 20.1% that induced MtrR. Overall, RamR’s chemical preference is nitrogen driven while MtrR’s preference is driven by several different axes. Nitrogen motifs make up the top five classes responsible for highest RamR induction: quinoline, tertiary amine, basic nitrogen, piperidine, and secondary amine. Four of the five motifs describe largely the same compounds, since every secondary and tertiary amine in the library also belongs in basic nitrogen, as are 83% of piperidines and 41% of quinolines. Conversely, the chemical classes that make up MtrR response do not share a common core: nitro, quinoline, phenol, tertiary amine, and piperazine. Secondary amine (328 compounds) is enriched in RamR response with RamR responding to 24.1% of compounds carrying secondary amine compared to MtrR at 14%, which is below the 16% baseline response.

Ranking the library compounds by topological polar surface area reveals that RamR response declines as compounds increase in polarity, falling from 42.9% response rate in the least polar tenth (median 18 Å²) to 1.5% in the most polar (median 182 Å²), whereas MtrR response only fell from 23.3% to 13.3% along the same span. Since the measurement of both biosensors only differ in the multidrug regulators expressed, the disparity in polarity tolerance is not due to cell uptake and more likely indicates genuine preference from either biosensor.

### Computationally predicting ligand response

Large chemical screens are useful in identifying the regions of chemical space preferred by promiscuous multidrug regulators, but wet lab assays are resource intensive and remain a scaling bottleneck for large-scale mapping of chemical-protein interaction. While it is not yet feasible for computational tools to predict precise chemical-protein activity pairs, being able to extend chemical screens to *in silico* screens would offer a rapid way to decide which generalist scaffold to choose for evolution towards a novel compound and thereby streamline biosensor engineering. We envision that future biosensor engineering campaigns would involve active incorporation of computational models and large datasets, where model predictions are tested and fed back to improve model performance. Towards this vision, we sought to evaluate not only the performance of different computational approaches, but also the amount of experimental data required to improve each approach. Using our primary screen dataset as two training sets, we selected four prediction strategies that differ in their required inputs to see how each strategy makes use of the chemical-protein interaction dataset. Activity labels were assigned based on whether a library compound reached response above 3-fold in the corresponding biosensor. To ensure that chemical representation stayed consistent for all four methods, compounds were converted to their canonical SMILES and represented by 768-dimensional MoLFormer embeddings. The examined methods include: nearest-neighbor chemical similarity (kNN), a fitted decision boundary (SVM-RBF), learned features (MIMO CNN), and structure-based co-folding. The co-folding scores were a consensus of RoseTTAFold3 and Boltz-2 predictions for RamR and MtrR against 3,356 ligands and use only the multidrug regulator sequences as input and no experimental activity labels. (**Figure 3A**). Each method returns a ranked compound list, which were scored the same way against measured activity on compounds held out from training. Train and test sets were separated by an ECFP4 Tanimoto coefficient of 0.50 or below to ensure that models are not evaluated on memorized compounds, with the test set fixed at approximately 20% of compounds over ten independent splits.

**Figure 3.**
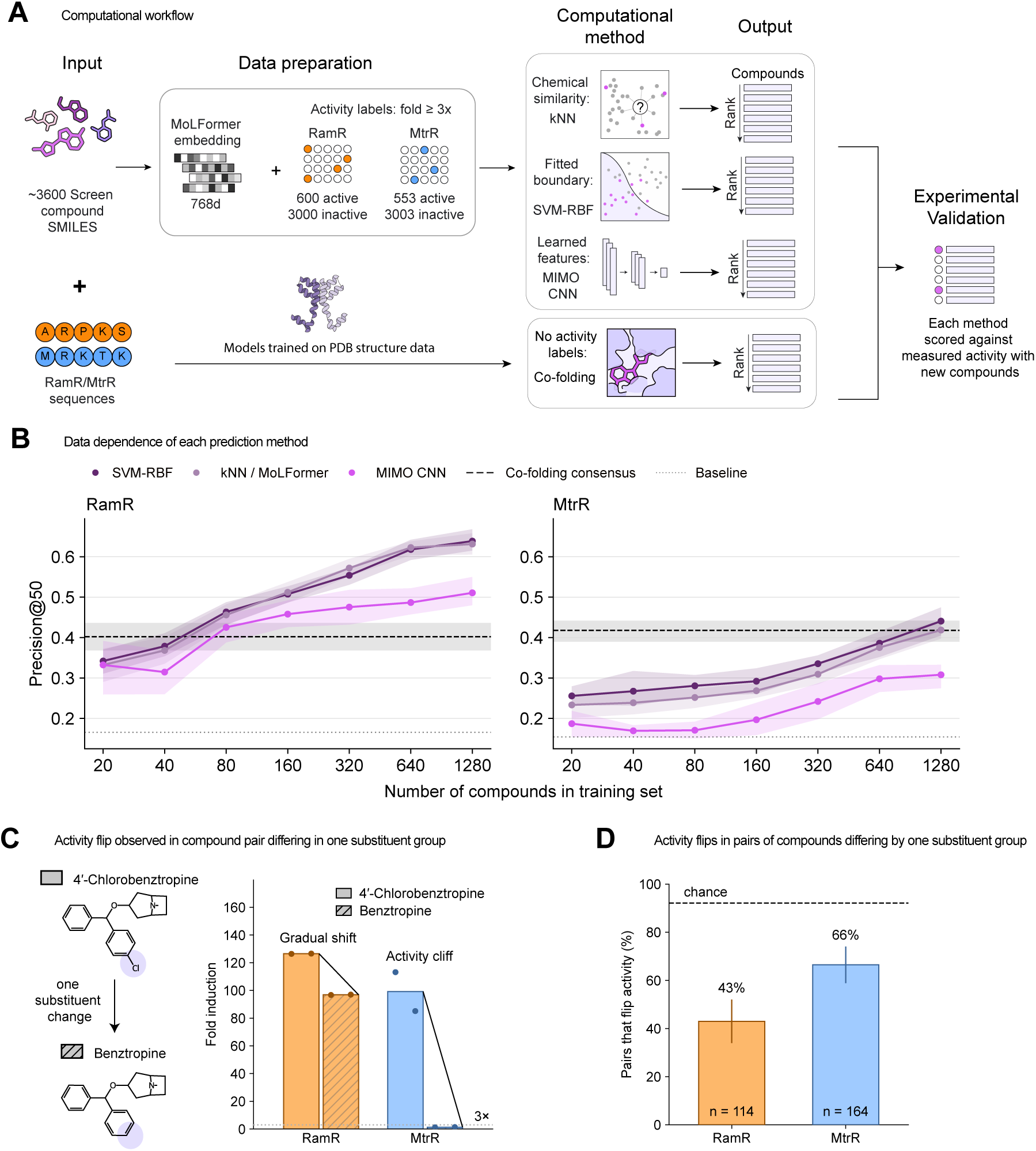
Evaluation of computational approaches for ligand prediction. **A.** The ∼3600 screen compounds were converted into canonical SMILES and embedded in 768-dimensions using MoLFormer embeddings, which were labelled independently into two datasets for RamR and MtrR. These activity labels were used as input for three computational methods requiring experimental labels: kNN, SVM-RBF, and MIMO CNN. The performance of these models was compared to co-folding, which requires no experimental activity labels. The outputs for all four methods were ranked compound lists, which were then experimentally evaluated. **B.** The precision@50 of all three activity label-dependent methods were compared at fixed training set compound quantities. They were compared to the co-folding consensus and the random selection baseline. **C.** Activity flips are observed in the compound pair: 4′-chlorobenztropine and benztropine, which differ only in a para-chlorine on one phenyl ring. **D.** Over 100 compound pairs differing by one substituent group with at least one active member in both RamR and MtrR were examined, compared to the activity flip rate at 92% from chance alone.

To answer how much screening data can improve the performance of each computational strategy, we trained each method on nested subsets of 20 to 1,280 compounds, and scored each method’s top-50 predicted active compounds against the two references: the co-folding consensus and the random base rate. (**Figure 3B**). For models trained on RamR’s dataset, all three methods started below the co-folding reference at 20 to 40 training compounds and exceeded its performance by 160 compounds. At 1,280 compounds, SVM-RBF reached 63.9%, kNN reached 63.1%, and MIMO CNN reached 51.1%, compared to the no-label baseline co-folding consensus at 40.2%. (**Figure 3B**). For models trained on MtrR’s dataset, the same methods improved far less on the same amount of data. None of the methods with activity labels outperformed the co-folding reference until 1,280 training compounds, where SVM-RBF reached 44.1% and kNN reached 41.9% against co-folding at 41.8%, with MIMO CNN never having surpassed co-folding, ending at 30.8%. Although the two multidrug regulators had similar activity rates across the screening library, they differed greatly in how much experimental data was able to improve model performance, if at all. For RamR, it takes roughly 160 experimental compounds before the performance of a learned model can exceed that of a structure-based model that does not need any experimental labels. For MtrR, even at 1,280 experimental compounds, the performance of learned models barely exceeded co-folding.

Evidently, the disparity in each biosensor’s learnability is caused by something other than the number of active compounds. We reasoned that since all three label-based methods rest on the assumption that compounds resembling known actives are themselves likely to be active, comparing activity in compound pairs that share a common core but differ at a single substituent position would directly probe that assumption. (**Figure 3C**). One such example pair is 4′-chlorobenztropine and benztropine, which differ only in a para-chlorine on one phenyl ring. In RamR, response was high to both compounds at 126-fold and 97-fold, respectively. In MtrR, response was high for 4′-Chlorobenztropine at 99-fold, but dropped to 1.3-fold for benztropine, below the 3-fold hit-calling threshold. A single substituent change was well tolerated by RamR but effectively turned the response off in MtrR (**Figure 3C**). To establish whether that pair was representative of a more generalizable pattern across the whole library, we examined all matched molecular pairs differing by one substituent group. For each biosensor, we calculated how often one member of such a pair was active while the other one was not. We compared the results from both biosensors against chance (92%), which is the expected rate if activity labels were assigned at random to these same pairs. The flip rate due to chance is high because the comparison is performed on pairs with at least one active compound, and random labeling seldom yields a pair where both compounds are active. The flip rate for RamR was calculated to be 49 of 114 (43%), while it was 109 of 164 pairs (66%) in MtrR. That both biosensors sit below the chance line suggests that they both retain local continuity in their response, but RamR retains considerably more continuity than MtrR. It seems that more of MtrR’s activity rests on cliffs, where one change between two closely related compounds more often leads to the response being switched on or off. This could be one explanation for why all the models trained on experimental labels required more experimental data to predict MtrR than RamR.

With two CNN models trained on the screening data from each biosensor, we sought to demonstrate their use case by screening *in silico* ∼100,000 pharmaceutically relevant compounds from the MolPort library. The screening outputs were ranked, and compounds were selected from dual-hit, RamR-selective, MtrR-selective, and negative classes. Since many compounds in the MolPort library required custom synthesis, the final list of 28 experimental validated compounds was limited by purchasability, and not exclusively the top-ranking compounds from each class. 9 of the 17 (53%) predicted RamR-activating compounds reached at least 3-fold response, well above the RamR library hit rate of ∼16%. However, 4 of 11 predicted inactive compounds also induced RamR. For MtrR, 4 of 25 assayable compounds responded above 3-fold, with 3 compounds omitted due to toxicity. The activating compounds were evenly distributed between predicted-active and predicted-inactive, showing that the prediction did not meaningfully contribute to selecting enriched active compounds for MtrR. Additionally, 13 compounds that were not chosen by any models were scored against all four computational methods. These included five enantiomer pairs of chiral drugs and three steroids against both sensors. Four of these compounds were carried into the subsequent directed evolution campaign, where three yielded functional sensors after one round of evolution.

### Mutational robustness of two promiscuous binding pockets

Engineering multidrug regulators into functional biosensors remains challenging because mutations that improve target binding must do so without reducing the multidrug regulator’s ability to bind DNA. We therefore set out to identify and filter out the binding-pocket substitutions in both RamR and MtrR that break DNA binding. RamR and MtrR were expressed in a previously described evolution circuit, termed seamless enrichment of ligand-inducible sensors (SELIS). The SELIS circuit enables mutants that fail to bind DNA to be filtered out by both growth selection and FACS. Failure to bind DNA will turn on the fluorescence gene and turn off zeocin resistance. All mutation libraries for each biosensor were pooled, then enriched for DNA-binding mutants through growth selection and FACS, then characterized with next-generation sequencing. (**Figure 4A**).

**Figure 4.**
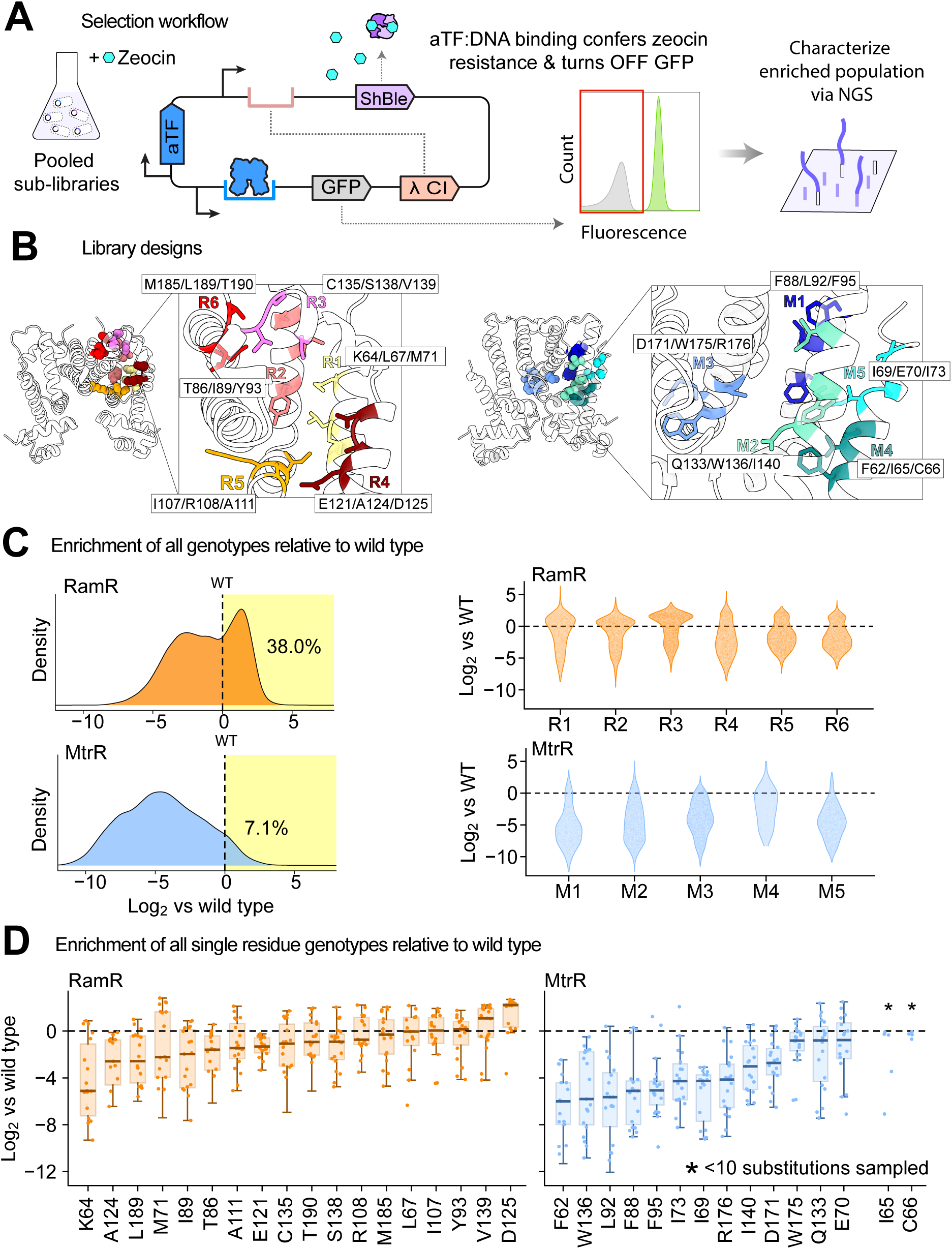
Evaluating mutational tolerance of the binding pocket. **(a)** SELIS circuit allows multidrug regulator mutants that fail to bind DNA to be selected out through FACS and growth-selection. Failure to bind DNA will turn on fluorescence expression while turning off ShBle gene expression which confers Zeocin resistance. All mutation libraries were enriched for functional DNA-binding then characterized via next-generation sequencing. **(b)** Six and five sets of three residues facing the ligand-binding pocket were mutated for RamR and MtrR, respectively. **(c)** The log2 change in frequency over the full selection normalized to the wild-type performance. In RamR, 38% of mutants scored higher than wild-type; in MtrR, 7.1%. Violin plots show the sub-library level distribution, with the percentage above wild type for RamR and MtrR. **(d)** Box and whisker plots show per-residue enrichment for single residue mutations only, ordered from least to most mutationally tolerant.

Mutational libraries were designed by site saturated mutagenesis at three proximal residues facing the ligand-binding pocket for combinatorial mutagenesis with degenerate NNS codons. For RamR, six sets of three residues were targeted (each set termed a “sub-library”), resulting in sub-libraries R1 through R6. Several of the targeted positions in RamR have successfully altered selectivity in prior work. For MtrR, there were five sub-libraries, M1 through M5. (**Figure 4B**). Both libraries were well constructed with 82.6% of possible RamR variants and 92.5% of MtrR variants observed before selection. Only 4 of 627 possible single mutations were absent, indicating that most dropout variants were double and triple mutants.

Analysis of enrichment data over two rounds of selection show that far more genotypes are preserved post selection in RamR mutants compared to MtrR mutants. To compare the mutational tolerance of the two biosensors, the log2 change in frequency over both rounds of selection was scored for all observed genotypes, normalized over each biosensor’s corresponding wild type performance. Out of the 17,376 RamR mutants that were measurable at every stage, 6,607 mutants or 38% scored above wild type, whereas for MtrR, only 867 of 12,189 mutants or 7.1% scored above the wild type, indicating that there are far more RamR mutations that beat its own wild-type performance than MtrR. This is further validated in sub-library level scoring, where four of five MtrR sub-libraries sat close together at only 4.9-8.8% enrichment above wild type while RamR’s sub-libraries saw not only greater enrichment above wild type but also more variance across sub-libraries. R3 is the most permissive sub-library, with 57.4% of mutants enriching above the wild-type, and R4, R5, and R6 being the least mutationally tolerant, with 23.2-23.7% above wild-type.

We zoom in on the residue-level mutational tolerance of both multidrug regulators by looking at single residue mutations where the genotype of the neighboring residues are the wild-type sequence. Not accounting mutants that failed to reach 10 reads in the initial pre-selection population, 321 of 342 (94%) possible single residues were scored in RamR and 249 of 285 (87%) possible single residues were scored in MtrR. I65 and C66 had fewer than 10 of their possible 19 substitutions reach 10 reads and were thus omitted in the analysis. Residues are organized from least to most mutationally tolerant based on the median score of each residue. In RamR, 4 of 18 residues (D125, V139, Y93, I107) had medians that sit at or above wild type, and 12 of 18 carry an upper quartile above it, indicating that mutation at these residues did not cause the mutants to be selected out. By contrast, none of the MtrR residues had median scores that surpassed wild type, and only 2 of 13 reached an upper quartile above wild type.

The tolerance ordering of the residues revealed that single-residue mutations do not necessarily categorize into the three residue windows in which the sub-libraries were originally assembled, as only 1 of the 11 sub-libraries, MtrR M1, occupied three adjacent positions. One sub-library can hold the most and the least tolerant residues, as seen in RamR R4, where D125 is the most tolerant residue in the panel, whereas A124 is the second least tolerant residue. Subsequent evolution campaigns can benefit from this insight by selecting the most mutationally neutral or tolerant residues, rather than entire sub-libraries.

### Evolvability of two promiscuous binding pockets

Having established RamR and MtrR as broadly responsive multidrug regulators across diverse chemical spaces, we set out to demonstrate their application as reusable scaffolds for sensing diverse compounds in a single round of evolution. A combination of screened library hits, ML-predicted hits, and compounds analogous to screened hits were used to select target compounds for evolution. We previously observed RamR’s ability to mutate into sensors with orthogonal selectivity from just a few residue mutations^3,12^. We wanted to find out if this trait can be observed with other chemical enantiomer pairs. From the large chemical screen, we identified seven RamR-responsive compounds that exist as enantiomers as targets for RamR evolution. An additional compound, the R/S enantiomers of ketamine, was not in the large chemical screen but was predicted to be RamR-responsive by all four computational approaches. These eight targets are all drugs whose enantiomers differ in pharmacological activity such as potency and toxicity: Praziquantel, Omeprazole, Bupivacaine, Citalopram, Vesamicol, Ketamine, Tomoxetine, and propranolol^17^. Biocatalytic pathways already exist for several of these compounds (S-omeprazole, propranolol, R-tomoxetine), so the availability of enantioselective biosensors can readily enable large-scale screening for productive strains and enzymes. Evolution targets for MtrR were selected on a similar basis. From the large chemical screen, MtrR was responsive to the racemic and/or one isomer of the compounds Bay K8644, resveratrol, ibuprofen, and equol, as well as isomers pairs of the flavonoids apigenin and genistein, quercetin and morin, and kaempferol and luteolin. We added fisetin, a structural isomer of these flavonoids that was not present in the screening library. In addition to these targets, we were motivated by MtrR’s large hydrophobic cavity and its known binding of hormones such as estradiol and testosterone^18,19^ to evolve it against a panel of twelve hormones: formestane, androstenedione, exemestane, boldione, ethinyl estradiol, mestranol, 11β-hydroxytestosterone, 16-epiestriol, estradiol, 17α-estradiol, estrone and estriol.

Starting with the pooled gene libraries for MtrR and RamR, which were already enriched through growth selection and FACS for mutations that do not break DNA binding (**Figure 4**), we screened for activated sensor mutants by plating on agar containing the target ligand (**Figure 5A**). After just one round of evolution, we identified RamR mutants with improved sensitivity and/or selectivity for thirteen of its sixteen target chemicals (Figure 5B). The two enantiomers of one chiral drug target are counted as two distinct targets, for example the S and R enantiomers of ketamine would constitute two targets for evolution. For four of eight chiral targets we obtained enantioselective sensors for both enantiomers. A sensor was counted as enantioselective if it showed ≥2-fold preference for one enantiomer over the other and exceeded the wild type’s preference in that direction. For each compound, both sensors are reported at the lowest tested dose at which both met that threshold while inducing ≥2-fold on their preferred enantiomer: bupivacaine (RamR-5 4.9× R, RamR-10 3.2× S, at 15.6 µM), ketamine (RamR-21 2.1× R, RamR-82 3.1× S, at 250 µM), praziquantel (RamR-43 14.5× R, RamR-39 2.7× S, at 125 µM), vesamicol (RamR-72 7.0× (+), RamR-77 3.6× (−), at 111 µM).

**Figure 5.**
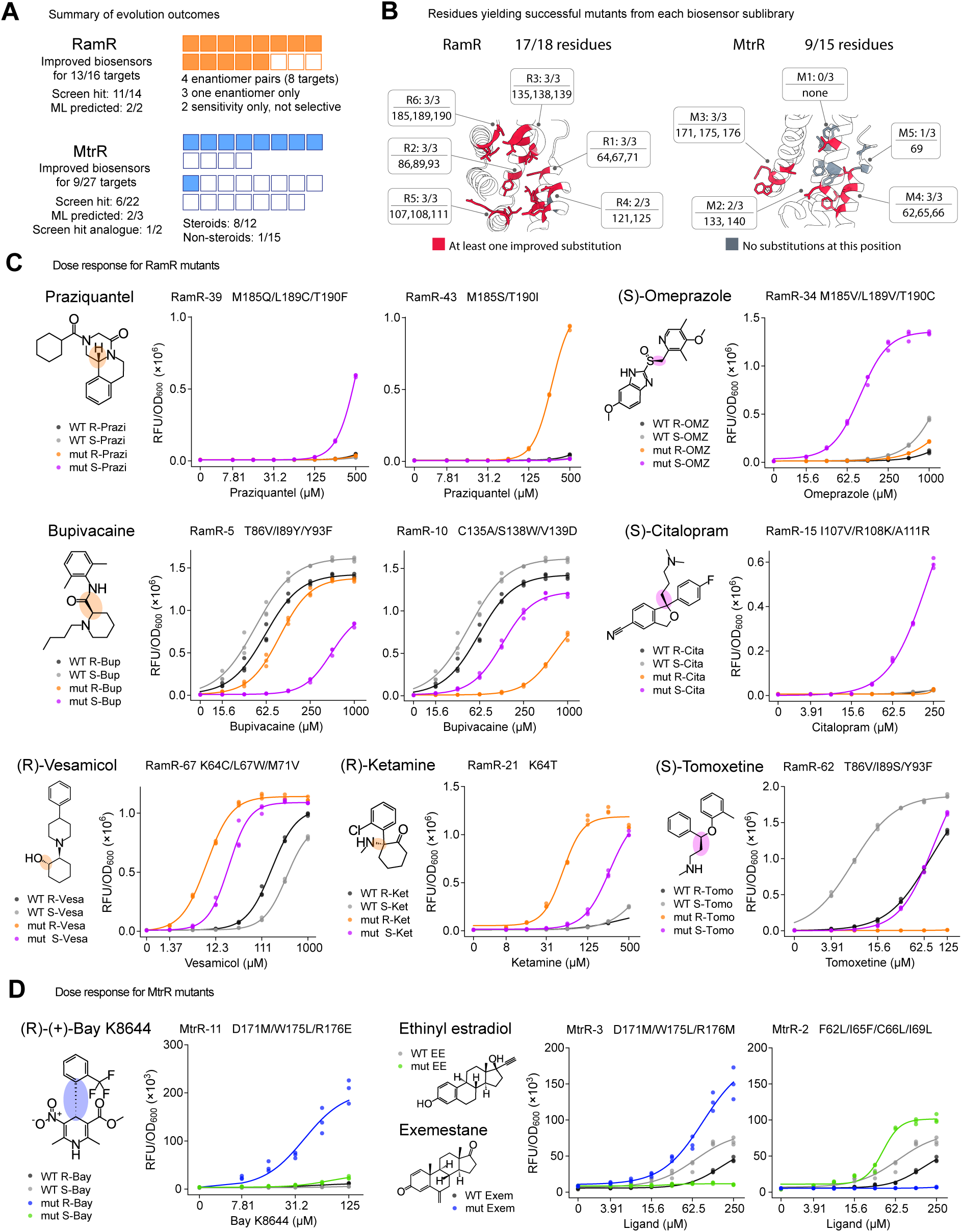
Evolution of two promiscuous biosensors towards improved selectivity and sensitivity for diverse chemical targets. **(a)** Summary of biosensors which improved on sensitivity, selectivity, or both, from one round of evolution. 16 total targets (8 pairs of chiral drugs) were selected for RamR, 14 were hits identified from the large chemical screen, and 2 were computationally predicted hits. There were enantioselective variants identified for 4 enantiomer target pairs, and 3 variants identified which responded to only 1 enantiomer for 3 targets. 2 variants were selected for only improved sensitivity while showing no enantioselectivity. 27 total targets were selected for MtrR, 22 were hits identified from the large chemical screen, and 3 were computationally predicted hits, and 2 were selected as analogue compounds to hits from the chemical screen. Improved MtrR variants were found for 8 out of 12 steroid targets, whereas only 1 out of 15 improved variants were identified for non-steroid targets. **(b)** Improved variants emerged from 17 of 18 mutated residues for RamR, but only 9 of 15 mutated residues for MtrR. A much smaller subset of the targeted MtrR residue mutations was productive. **(c)** Dose response for select RamR variants, with chiral centers highlighted on chemical structures. **(d)** Dose response for select MtrR variants.

For three of eight chiral drug targets, we obtained improved sensors for only one enantiomer: citalopram (RamR-15 56× S), omeprazole (RamR-34 14.2× S), tomoxetine (RamR-62 140× S). However, two of these single-enantiomer sensors, RamR-62 for S-tomoxetine and RamR-15 for S-citalopram, are amongst the top three most selective RamR mutants from the entire campaign. Notably, the wild-type RamR protein barely discriminated between the S-citalopram and R-citalopram at all. The most sensitive mutant from the campaign is RamR-67, with an EC_50_ of 8.0 μM for (+)-vesamicol, a 22x improvement from the wild-type response.

We observe that across the RamR campaign, gains in enantioselectivity predominantly arise from losing response to the opposite enantiomer rather than from gaining response to the target enantiomer. This is best illustrated by the enantioselective mutants for bupivacaine where both sensors have higher EC_50_ values for its preferred enantiomer compared to the wildtype: RamR-5 responds 5x more to R-bupivacaine than S-bupivacaine and has EC_50_ = 96 μM compared to the wild-type = 61 μM; RamR-10 responds 5.2x more to S-bupivacaine and has EC_50_ = 129 μM compared to the wild-type EC_50_ = 45 μM.

We identified MtrR mutants with improved sensitivity and/or selectivity performance to the wild-type for nine of its twenty-seven targets. This includes eight hormones: Andro, Boldione, Ethinyl estradiol, exemestane, estriol, estradiol, 16-epiestriol, formestane, and the R enantiomer of the drug Bay K8644. The twelve targets in the hormone panel are closely related: pairwise ECFP4 Tanimoto similarity medium = 0.35, and two pairs, estriol and 16-epiestriol, and estradiol and 17α-estradiol are stereoisomers. None of the identified MtrR mutants reverses the wild-type’s binding preference. In the dose-responses for Bay K8644, the wild-type peaks at 4.1x increase for the R enantiomer and 2.36x increase for the S enantiomer (EC50 49.3 μM and 84.5 μM, respectively). We identified ten mutants with improved sensitivity over the wild-type, all R-preferring. The most sensitive mutant, MtrR-10, has an EC50 for R-Bay below the lowest test dose (<7.8 μM, compared to wild-type EC50 = 49.3 μM), and a 7.6x EC50 preference for R over S compared to the wild-type of 1.7x.

Following the same pattern, nearly all the selected mutants for hormone target showed identical preference rankings as the wild-type. MtrR’s improved biosensors are most dominated by hormones, 8 of 12 hormone targets yielded an improved mutant, compared to only 1 of 15 non-hormone targets. In the three mutants selected for binding to androgens, all preferred boldione, just like the wild-type. We screened MtrR WT and MtrR-1, and MtrR-2, against a panel of seven hormones (median pairwise Tanimoto 0.61, range 0.43-1.00) to assess their orthogonality. Both mutants gave nearly identical preference rankings to the wild-type, the only exception is that MtrR-1 prefers estriol over estradiol (12.7-fold vs. 8.0-fold induction) whereas the wild-type shows the reverse (3.1-fold versus 4.7-fold).

Wild-type MtrR, MtrR-3, and MtrR-15 were likewise compared against a separate panel of four hormones: exemestane, androstenedione, boldione and formestane (median pairwise Tanimoto 0.51, range 0.39-0.62). MtrR-3 gained significantly improved sensitivity for Exemestane (6.3-fold lower EC50 than wild-type) but retained the wild-type’s exact compound preference ranking. MtrR-15’s ranking differed only in that it preferred boldione over exemestane by 1.3x where the wild-type prefers exemestane by 1.9x. For ten out of twenty-seven (37%) of the chemicals in our target panel for MtrR, we observed no fluorescent colonies on agar containing the target ligand, including compounds to which the wild-type responded above 3x in the 200 µM single-dose panel: kaempferol (6.75x) and luteolin (3.60x) (sup figure of WT response).

Interestingly, the best performing MtrR mutants came from targets in the same panel to which the wild-type only showed a weak response: boldione (1.59x), androstenedione (0.81x), formestane (1.04x), and both Bay K8644 enantiomers (1.26x R, 0.84x S) (Sup figure).

Conversely, in our evolution campaign for RamR, we obtained mutants for every target to which the wild-type responded above 3x in the single-dose panel, and for two targets where it did not: the R enantiomers of praziquantel (2.3x) and omeprazole (3x). We did not observe a similar correlation in either direction between MtrR wild-type’s response to its target panel and the evolvability of its mutants. RamR biosensors were selected from 17 of 18 mutated positions, covering all six sub-libraries. MtrR, on the other hand, only had improved biosensors from 9 of 15 mutated positions, with sub-library M1 not represented at all, and only one position from sub-library M5 represented. Despite the RamR and MtrR’s many differences in the wild type’s chemical preferences and their evolutionary trajectory, our evolution platform was able to yield improved biosensors for both multidrug regulators in just one round of evolution.

## Discussion

In this work, we present a strategy for engineering genetically encoded biosensors for a broad range of chemicals in a single round of evolution. Large-scale characterization of the binding response of two multidrug regulators, RamR and MtrR, identified response to approximately 16% of a library of 3,476 pharmaceutically relevant compounds, revealing new regions in chemical space where either protein may serve as a scaffold for evolution. This is far broader chemical promiscuity than their prior characterizations had suggested^18–21^. Previous large-scale efforts have characterized variant libraries either against a smaller ligand panel^13^ or under a selection that returns only responders^22^, but have not been undertaken for mapping the wild-type protein response to a large chemical library. Such datasets, collected across more protein scaffolds, would enable chemical-agnostic biosensor design by allowing a bioengineer or a computational model trained on both the responses and non-responses to choose the scaffold most likely to respond to a target ligand.

We assessed the usefulness of our experimental data in training models to predict ligand binding to a given scaffold, measured as the number of experimentally labelled compounds needed before a model beats structure-based co-folding. We found that model performance was more dependent on the protein than the model type. MtrR needed eight times as much experimental data as RamR before any trained model matched co-folding performance. Since all three trained models generalize by chemical similarity, the higher number of activity cliffs in MtrR’s response landscape likely makes its response more challenging to learn. Therefore, the minimum experimental data required to train a model cannot be generalized between scaffolds.

Prior work has proposed that promiscuous protein functions may be more evolvable^8^. This was not the case across the two scaffolds we examined. Both RamR and MtrR responded to the chemical library at the same rate, but differed in the mutational tolerance of their binding pocket residues, with more than five times as many RamR pocket mutants retaining repression at the cognate operator as MtrR’s. To be a useful scaffold, a protein must be both promiscuous and evolvable, and promiscuity alone could predict how readily a scaffold could be engineered into a biosensor.

Wild-type response was likewise an asymmetrical predictor to which compound would yield a sensor. While 14 of 16 RamR targets were selected based on wild-type response, and improved sensors were obtained for all RamR targets, only one improved sensor was obtained for the 14 MtrR targets chosen based on wild-type response. However, improved sensors were obtained for 8 of the 12 steroid targets selected based on known-ligands^19^ of MtrR. While wild-type MtrR did not respond appreciably to the three steroid targets ranked the highest by our computation models, two of three targets yielded improved sensors after a single round of evolution. Model predictions are therefore useful for not only predicting wild-type response, but also for reaching chemistry accessible through evolution.

Mutability also differed between the two proteins. Improved designs came from 17 of RamR’s 18 mutated residues but only 9 of MtrR’s 15. The positions which yielded the most improved variants were not those whose substitutions most often survived selection for intact DNA binding. While the DMS datasets collected are useful in helping guide design of these two specific scaffolds, we do not have a way to predict the most “high value” residues to target in evolution to yield improved binders to targets while preserving DNA binding. This underscores the value of large-scale protein variant data in enabling access to chemistry beyond what the wild-type responds to, as well as in elucidating the connection of residue positions and their mutability and evolvability.

Beyond facilitating biosensor design, our dataset on inducers of RamR and MtrR is a resource for predicting efflux induction in pathogens. Both proteins gate multidrug efflux in their native hosts – RamR through *ramA*^21,23^ and *acrAB-tolC*^24^ in Salmonella and Klebsiella, and MtrR directly over *mtrCDE*^25^ in *Neisseria gonorrhoeae*^26^. The 813 compounds reported in our dataset to relieve repression includes co-administered drugs and dietary phenolics and could serve as candidates for priming efflux in those species.

While our approach makes important progress towards a chemical-agnostic biosensor design workflow, several limitations must be addressed before its potential can be fully realized. All biosensor responses were measured in cell-based assays with the genetic circuit hosted in *E. coli.* As such, response is bounded by membrane permeability and shaped by host efflux, uptake and endogenous enzyme activity, any of which may alter the concentration that reaches the sensor. For our screened library of mostly soluble, drug-like small molecules, these effects are likely modest, but they limit access to other regions of chemical space. These factors make negative screen data, which makes up three-quarters of the dataset, ambiguous, as it cannot distinguish between no binding, no cell entry, no intact compound, or no viable host cell. Since a decision boundary is fitted to both positive and negative data, convolution of negative results undermines the quality of the dataset for model training. This could be overcome by using purified protein or cell-free expression, which would remove the host from the measurement and provide better resolution into what a negative result means.

Many of the above-mentioned limitations point to the same future direction: more high-quality data for more promiscuous scaffolds. No single scaffold will cover the entirety of chemical space. Protein hormone PYR1 has been shown to bind cannabinoids and organophosphates, and *de novo* designs yield binders for pre-specified targets, each providing a different path to chemistry beyond what we show here for RamR and MtrR. We envision that future work will map both the chemical response landscape and the residue mutability of many more scaffolds to achieve chemical agnostic biosensor design. Our data-driven strategy for generalizable biosensor design sets a foundation for accelerating the pace of biosensor generation, so we can focus more on applications rather than on how best to build a biosensor.

## Methods

### Strains, plasmids, media and chemicals

E. coli DH10B (New England Biolabs) was used for all routine cloning and directed evolution. All biosensor systems were characterized in E. coli DH10B. LB Miller (LB) medium (BD) was used for routine cloning, fluorescence assays, directed evolution and orthogonality assays except in the high-throughput screening assay and otherwise noted. M9-glycerol medium, composed of the following filter-sterilized components: 33.9 g l^−1^ disodium phosphate, 15 g l^−1^ monopotassium phosphate, 2.5 g l^−1^ sodium chloride, 5 g l^−1^ ammonium chloride, 100 μmol l^−1^, CaCl2, 2 mmol l^−1^ MgSO4, 0.2% casamino acids and 0.4% glycerol, was used for all high-throughput screening assays. LB with 1.5% agar (BD) plates were used for routine cloning and directed evolution. The plasmids described in this work were either purchased as plasmids from Twist Biosciences or cloned using Gibson and Golden Gate assembly and standard molecular biology techniques. Synthetic gene fragments were obtained as eBlocks from IDT or as Gene Fragments from Twist Biosciences. Primers were purchased from IDT and Azenta Life Sciences. All DNA amplification was done with KOD One PCR Master Mix from Toyobo. All chemicals acquired for chemical screening, except in the high-throughput screening assay, were purchased from AmBeed, MedChemExpress, Tocris Bioscience, Cayman Chemicals, LGC Biosearch Technologies, Enamine and TargetMol. When possible, chemicals are purchased as powder then made into 100 mM stocks dissolved in 100% DMSO.

### Biosensor circuit construction and single-dose response assay

Promoters for all multidrug regulators were derived from sequences in literature. Each multidrug regulator is constitutively expressed on a circuit carrying its cognate operator-containing promoter upstream of a fluorescent reporter, then transformed into DH10B cells, which were plated on LB agar plates with appropriate antibiotics. Separate colonies were picked for each transformation as biological replicates and grown overnight. The following day, 20 μl of overnight culture is used to inoculate 900 μl LB medium in 2-ml 96-deep-well plate (Corning, P-DW-20-C-S) sealed with an AeraSeal film (Excel Scientific). Cultures were grown at 37 °C in a shaking incubator at 1000 rpm for 2 hours or until OD_600_ = 0.5-0.7 and then induced with 100 μl of LB medium containing 2 mM of the target ligand, resulting in a final concentration of 200 μM in the assay well. The cultures were grown for an additional 4 hours in the same conditions as previously stated and subsequently centrifuged (4,000 x g for 10 minutes at 4°C). Supernatant was removed and cell pellets were resuspended in 1 ml PBS (137 mM NaCl, 2.7 mM KCl, 10 mM Na2HPO4, 1.8 mM KH2PO4, pH 7.4). 100 μl of the cell resuspension for each assay well as transferred to a 96-well microtiter plate (Corning, 3904), from which the fluorescence (GFP-excitation = 475 nm and emission = 509 nm; RFP-excitation = 569 nm and emission = 600 nm) and absorbance (600 nm) were measured using a plate reader (BioTek Synergy H1). Response is reported as normalized RFU (RFU/OD600) and fold induction (RFU/OD600 of a compound well divided by the mean RFU/OD600 of the no-compound control wells on the same plate). Single-dose response assays were performed in biological duplicates.

### Dose-response assay

Strains containing the plasmids of interest were cultured following the method described for the single-dose response assay above. After 2 hours or upon reaching OD_600_= 0.5-0.7, cultures were induced with the target compound diluted into 8-point concentration curves. All curves include a no ligand point as negative control. Specific dilution steps differ for each compound and are specified in the assay results. All dose-responses were performed in biological triplicates.

### High-throughput screening assay

All high-throughput screening assays were performed at the ICCB-Longwood screening facility at Harvard Medical School. All multidrug regulators used in the high-throughput screening assay were expressed on plasmid circuits carrying its cognate promoter sequence upstream of RFP. Three commercial libraries were screened in total: Selleck FDA-approved 2023, Tocriscreen Mini 3, and eMolecules bioactives. In total, 4,184 compound wells were assayed across 14 plates for two multidrug regulators in biological duplicates, at 200 μM final ligand and 2% DMSO concentration. In summary, 1 ml of overnight culture grown in LB media was used to inoculate 50 ml of M9-glycerol medium. The cells were grown at 37 °C with shaking at 250 rpm to OD_600_=0.5-0.7, at which point they were dispensed using the Thermo Multidrop Combi into 384-well assay plates (Corning 3764). Liquid transfer of library compounds were performed by pin transfer using the Epson T6-602s SCARA robot. The assay plates were then incubated for 18 hours at 37 °C with shaking at 1000 rpm. Each plate carried 32 no-compound negative controls (DMSO only) and 32 known-substrate positive controls. The following day, fluorescence (RFP-excitation = 569 nm and emission = 600 nm) and OD600 (600 nm) of the assay plates were read on the Revvity EnVision plate reader. Dose-response assays for hit confirmation were performed in the same way, except liquid handling was done using the Tecan D300e digital dispenser into 12-point two-fold serial dilution curves from 0.1 to 200 μM.

### Screen data processing, quality control and hit calling

Per-plate Z’ was computed from the positive and negative control wells. Per-well fold induction is calculated from the plate’s averaged negative controls. A compound was determined as active if the averaged fold induction across both duplicates is above 3-fold. A well is labelled “toxic” when OD600 at 18 hours is below OD600 at time 0 in both replicates. Autofluorescence cutoff is marked at 3-fold standard deviation of the plate’s negative well at T0. Wells marked autofluorescent was marked but not automatically omitted from data-analysis.

### Data preparation for computational models

Screened compounds were filtered in the following way: 4184 compound wells → 4,110 unique raw SMILES → 3,951 canonical SMILES → 3,535 salt-stripped parents → 3,510 stereo InChIKeys → 3,476 chemical entities (stereo-aware regrouping) → 3,371 passing QC on at least one sensor → 3,362 usable on RamR and 3,306 on MtrR → 3,297 measured on both. Canonical SMILES were represented using 768-dimensional MoLFormer-XL embeddings for all experimental label-based methods. Splits were constructed based on ECFP4 Tanimoto over ten independent splits. Test compounds are accepted greedily, subjected to ≤0.50 Tanimoto to all other test compounds until the test set reaches 20% of compounds. Remaining compounds only join the training set if its maximum Tanimoto to any test compound is ≤0.50, and is otherwise discarded, resulting in 21-27% of compounds being discarded by construction.

### Models and co-folding

Three methods using experimental labels were given identical inputs: Nearest-neighbor chemical similarity (kNN), a fitted decision boundary (SVM-RBF) and learned features (MIMO CNN). Compounds were embedded using 768-dimensional MoLformer embeddings of the compound’s canonical SMILES, and the experimental activity labels were determined at least 3-fold above baseline response. Each of the three methods returns a continuous score which is used to rank the compounds. Co-folding used RoseTTAFold3 and Boltz-2 over 2 proteins and 3,356 ligands, forming 6,712 complexes per predictor, with each complex predicted five times and the top ranked pose retained. RamR sequence from UniProt Q8ZR43 (transcriptional regulator RamR, Salmonella enterica serovar Typhimurium LT2, 193 aa) and MtrR sequence from UniProt P39897 (HTH-type transcriptional regulator MtrR, Neisseria gonorrhoeae, 210 aa) were taken as input, along with library compounds which were supplied as SMILES. The consensus score is an equal-weight rank-sum over the percentile ranks of RoseTTAFold3 interface pTM, the Boltz-2 confidence score and the Boltz-2 binary affinity probability. The three percentile ranks were summed with equal weights, and compounds were ranked from highest to lowest by that sum.

### Matched molecular pair analysis

To identify compounds differing by a single structural change, library SMILES were fragmented at one acyclic bond with RDKit’s rdMMPA and grouped by shared core. Pairs were retained only where the variable fragment had ≤13 heavy atoms, the two fragments differed ≤8 heavy atoms, and the shared core was at least twice the size of the larger fragment, which yielded 836 pairs across 841 compounds. A pair was scored as flipped when one member induced the sensor at least 3-fold and the other did not, computed over the pairs in which at least one compound was active. The chance rate was obtained by shuffling activity labels among the 841 compounds and computing the flip rate on the same pairs, with the conditioning applied after each shuffle to ensure that the rate was taken over pairs that had at least one active member. The reported value comes from the mean over 5,000 permutations (91.9% for RamR and 92.4% for MtrR), and it gives the estimated flip rate if structure carried no activity information.

### Sub-library growth selection and FACS

Mutational libraries were designed by site saturated mutagenesis at three proximal residues facing the ligand-binding pocket for combinatorial mutagenesis with degenerate NNS codons. For RamR, six sets of three residues were targeted (each set termed a “sub-library”), resulting in sub-libraries R1 through R6. For MtrR, five sets of three residues were targeted, resulting in sub-libraries M1 through M5. Each sub-library for RamR and MtrR were cloned and transformed into E. coli separately. Transformation efficiency always exceeded 10^6^ for each round of selection, indicating several fold coverages of the library. Transformed sub-libraries were independently cultured in 50 mL of LB media containing appropriate antibiotics at 37°C, shaking at 250 rpm. Baseline samples were incubated with 100 µg ml^−1^ carbenicillin for plasmid maintenance, and growth selection samples were incubated with an additional 100 µg ml^−1^ of zeocin. Upon reaching OD_600_ of 0.8, 5 mL from each sample was pelleted via centrifugation at 10,000 x g for 5 min then frozen at −20°C for DNA purification later. The remaining sublibrary cultures were normalized to OD_600_ of 0.5 then pooled and kept on ice until FACS.

### Cell preparation for FACS

After pooling, library samples were pelleted via centrifugation at 10,000 x g for 5 min then washed twice in PBS. Pellets were resuspended in PBS and diluted to OD_600_ of 0.05. Two samples were analyzed for RamR and MtrR: baseline and post-antibiotic selection. Flow cytometry and sorting were performed on a Sony SH800S cell sorter at the Wyss Institute. Settings were determined by adjusting sensor gains on the wild-type SELIS control strains, and the threshold was set on forward scatter at 0.50% to visualize the cell population on the forward versus side scatter plot. The gating hierarchy was determined using negative controls by selecting single GFP-negative cells: cells on forward versus side scatter, singlets on forward scatter width versus height, then a GFP-negative gate on FL2 versus side scatter. GFP was excited using the 488 nm laser and collected in the FL2 channel. FACS was performed on the post-antibiotic selection samples at excitation: 475, emission: 509, keeping non-fluorescent cells gated on cells expressing wildtype SELIS RamR and MtrR plasmids. Five million GFP-negative cells were bulk sorted from each library using a 70 µm chip in two-way tube mode at 90.1% (RamR) and 89.0% (MtrR) sort efficiency, then recovered to OD600 0.8 in 50 mL of 2xYT media consisting of 16 g l^−1^ tryptone, 10 g l^−1^ yeast extract, 5 g l^−1^ NaCl, then frozen at −80 °C in 50% glycerol.

### DNA preparation and Next-Generation Sequencing

Frozen pellets from each sub-library were thawed and miniprepped using the Monarch Plasmid Miniprep Kit from New England Biolabs and pooled after normalization. The biosensor coding sequence was amplified from 20 ng of the pooled library DNA in a 12-cycle PCR and primers NZP315 and NZP316 for RamR and NZP309 and NZP311 for MtrR. The amplicons were cleaned up using the Monarch Spin PCR & DNA Cleanup Kit from New England Biolabs. In total, 6 samples were submitted for Next-Generation Sequencing using Illumina NextSeq 2000, 2×300 bp paired-end (P1 600-cycle) at the Bauer Core Facility at Harvard University: Pre-zeocin RamR, post-zeocin RamR, post-FACS, RamR, pre-zeocin MtrR, post-zeocin MtrR, and post-FACS MtrR. The resulting amplicons were 568 bp for RamR and 528 bp for MtrR, leaving 32 bp and 72 bp of read overlap respectively.

### Read processing and genotype calling

Paired reads were merged into single full-length amplicon reads with fastp 1.3.6, so that one read spans all three mutated residues of a sub-library. Merged reads shorter than 350 bp were discarded. Merging returned 42,636,354 reads from 63,098,498 read pairs. Each merged read was then located by a 20 bp anchor sequence within its first 60 bp and compared codon by codon against the reference coding sequence, with reads requiring edits over 10% of their length rejected as unalignable, leaving 38,702,573 usable reads. Reads carrying more than three mismatched codons outside the three designed mutated codons were discarded, which removed 2.6-6.0% of reads per sample. Each remaining read was assigned to a single sub-library with wild-type separated out, resulting in 24,358,241 reads carrying a usable genotype.

### Biosensor evolution using SELIS

The pooled mutant library post FACS was thawed and cultured in 50 mL of LB media containing appropriate antibiotics at 37°C, shaking at 250 rpm until OD_600_ = 0.7. Then, 0.5 μl of culture was diluted into 1 ml LB medium, from which 100 μl was further diluted into 900 μl LB medium. 300 μl of this mixture was then plated across three LB agar plates containing appropriate antibiotics and the target ligand. Plates were incubated overnight at 37°C. The following day, the brightest colonies were picked and grown overnight in 1 ml LB medium containing appropriate antibiotics then screened according to the single-dose response assay as described above. Each assay plate includes at least two wells containing the same colony, one was induced with the target ligand, and one was uninduced to measure the fluorescence at baseline and to ensure that fluorescence resulted from addition of the target ligand. For evolution for selectivity, such as the case with enantiomer target pairs, the same clone was grown in an additional third well which was induced with the opposite enantiomer. Once the assayed clones were confirmed to be responsive to the target ligand, clones with the highest signal-to-noise ratio and/or highest selectivity were sequenced, miniprepped and transformed into DH10B cells, and then assayed according to the dose-response assay as described above.

### Statistics and reproducibility

All 96-well dose response assays were performed in biological triplicates. All single-dose assays were performed in biological duplicates. All assays performed at the ICCB-Longwood screening facility were in biological duplicates. Data for all single-dose assays are displayed as mean ±s.d..

No statistical test underlies the 3-fold hit calling threshold. No sample-size calculation was performed, samples were not randomized, and investigators were not blinded to sample identity, as all measurements are instrument readouts on defined strain-compound combinations. Statistical tests are confined to the methods. Substructure class enrichments were tested by Fisher’s exact test with Benjamini-Hochberg correction across classes. Intervals on matched molecular pair flip rates are percentile intervals over 10,000 bootstrap resamples of the pairs, and the corresponding chance rate is the mean over 5,000 label permutations. Model comparisons use compound-level bootstrap intervals.

## Data Availability

Protein sequence information was retrieved from the NCBI database: RamR, 3VVX_A; MtrR, WP_003693763.1; Bm3R1, WP_013083972.1; TtgR, AAK15050.1; TtgV, WP_014003968.1; MXV, WP_160829991.1; SCO4008, WP_011029378.1; CmeR, WP_002857627.1.

## Code Availability

Code used to generate bar plots, histograms, selectivity plots, and dose-response functions presented in this text are available upon request.

## Acknowledgements

Funding from the Wyss Institute (Director’s fund to P.A.S.) is acknowledged. Funding is acknowledged from the Harvard Medical School Synthetic Biology HIVE and Quadrangle Fund for Advancing and Seeding Translational Research (Q-FASTR).

## Author contributions

N.N.Z and S.d’O. conceived the project.

N.N.Z and S.d’O. designed experiments.

N.N.Z and S.d’O. tuning multidrug regulator circuits.

N.N.Z screened multidrug regulators with the small and large chemical libraries.

J.F. and A.G. trained and evaluated computational models, with support from N.N.Z.

N.N.Z. generated and analyzed next-generation sequencing data to evaluate regulator mutational robustness.

N.N.Z. performed directed evolution and analyzed data to evaluate regulator evolvability for new ligands.

The manuscript was written by N.N.Z and S.d’O. with support from J.F., A.G., and P.A.S. S.d’O. and P.A.S. supervised all aspects of the study.

